# Fine-scale local adaptation in a damselfly

**DOI:** 10.64898/2026.12.17.774167

**Authors:** Hanna M. Bensch, Anneli Brändén, Eyla Wågemark, Susanna Ibjer, Frederika Ahlqvist, Julia Dahlberg, Raviv Gal, Stephen P. De Lisle

## Abstract

Local adaptation is commonly expected to evolve across large geographic distances or along strong environmental gradients. To test for local adaptation on a fine spatio-environmental scale, we used one reciprocal translocation and one common garden experiment in the variable bluet (*Coenagrion pulchellum*) to examine adaptive divergence among populations within and among three nearby lakes. We found a nearly threefold larval survival advantage for mesocosms at their home site, compared to transplanted elsewhere, demonstrating a home-site advantage irrespective of within- or between-lake transfers. Populations also differed in larval size in both field and common garden conditions, and in their hatching success across temperature treatments. Together, our results demonstrate that local adaptation and population divergence can emerge over surprisingly fine spatio-environmental scales.

## Introduction

Local adaptation, where organisms have evolved traits to maximize fitness within their local environment (Blanquart *et al*. 2013; Kawecki & Ebert 2004; Savolainen *et al*. 2013) is a fundamental evolutionary process that generates diversity within and among species. Divergent selection pressures among populations can promote local specialization and ultimately contribute to speciation, the maintenance of genetic variation, and other processes (Futuyma 1987; Hereford 2009). Understanding where and how local adaptation evolves is central to explaining species’ evolutionary history and predicting their adaptive potential in changing environments (Baiotto & Guzman 2025).

Local adaptation is expected to evolve when populations vary in their local environmental conditions, which favor different locally adapted phenotypes (Kawecki & Ebert 2004). Gene flow can counteract this process by introducing maladaptive alleles and disrupting locally-adaptive gene combinations (Lenormand 2002). Nevertheless, local adaptation can evolve even at small spatial scales, where dispersal barriers or strong natural selection can facilitate microgeographic local adaptation (Richardson *et al*. 2014). The extent to which local adaptation is expected to evolve thus depends on the strength of selection for local advantage relative to the homogenizing effects of gene flow (Futuyma 1987). Additionally, phenotype-dependent habitat choice may facilitate local adaptation, if individuals prefer to stay within or selectively disperse to environments that maximize their fitness (Camacho *et al*. 2020).

Environmental differences between populations do not necessarily need to be large, nor populations geographic distances far, for local adaptation to evolve (Richardson *et al*. 2014; Urban *et al*. 2020). An increasing number of studies have demonstrated examples of local adaptation and divergence at relatively fine spatial scales (Bolnick *et al*. 2009; Clancey *et al*. 2024; Gosden & Svensson 2008; Martin *et al*. 2021; Relyea 2002; Urban & Richardson 2015; Walter *et al*. 2026). However, evidence for fine-scale local adaptation remains inconsistent and not observed in all systems. For example, Learmonth *et al*. 2026 found no indication of local adaptation among winter moths in relation to variation in host-tree phenology, despite profound environmental heterogeneity among individual trees. Moreover, studies have predominantly focused on systems where variation between habitats or focal species phenotypes suggest the potential adaptive divergence. If, and how, local adaptation can arise among populations experiencing more similar biotic and abiotic environments at fine spatial scales remains less well understood.

Studies on local adaptation have traditionally been conducted on populations separated at relatively large geographical scales, where gene flow is limited or environmental differences are large among populations (Richardson *et al*. 2014). Consequently, several studies have compared performance of individuals within and beyond species’ distribution ranges (Hargreaves *et al*. 2014), or examined closely related species or ecotypes across latitudinal gradients using correlative approaches (Angert *et al*. 2020; Kawecki & Ebert 2004; Wellenreuther *et al*. 2017). However, local adaptation is best tested using common garden and in particular reciprocal transplant experiments (Blanquart *et al*. 2013; Kawecki & Ebert 2004). Historically, such experiments have been conducted predominantly in plants, where experimental manipulations are more feasible (Hargreaves *et al*. 2020; Wadgymar *et al*. 2022). Although experimental field studies have provided insights on fine-scale local adaptation (e.g. Gosden *et al*. 2015; Learmonth *et al*. 2026), such studies remain comparatively rare. Thus, it remains an open empirical question whether fine-scale local adaptation is a common feature of animal populations.

The aim of this paper is to experimentally test for local adaptation in an animal system at a fine spatial scale, where environmental differences are relatively small and gene flow is likely to occur. To address this question, we combined two complementary experiments: a reciprocal translocation in the field and a common garden experiment in the laboratory, using the variable bluet, *Coenagrion pulchellum*, a common damselfly that breeds in a wide range of lakes, ponds, and wetlands in Sweden. Source populations and study sites were distributed across three neighboring lakes, providing within- and between-lake contrasts across a range of geographic distances on the scale of hundreds of meters to kilometers. By quantifying larval survival, body size, hatching success and phenology, we tested whether populations showed home-advantage and whether populations showed differences in their responses to temperature that indicated adaptive emergence among populations.

## Methods

### Study species and populations

The variable bluet (*C. pulchellum*; Figure 1a) is a widespread damselfly distributed from central Europe in the south to central Scandinavia in the north (Dijkstra 2020). It is commonly found at well-vegetated slow-moving or standing freshwaters. In Sweden, adults typically emerge from late May to July. Males are non-territorial and patrol vegetation close to the water to locate receptive females. After mating, the female oviposit inside submerged vegetation in the water column (Corbet 1999). Egg development normally takes one to two weeks, after which larvae hatchlings overwinter as aquatic larvae and typically emerge the following spring.

**Figure 1.**
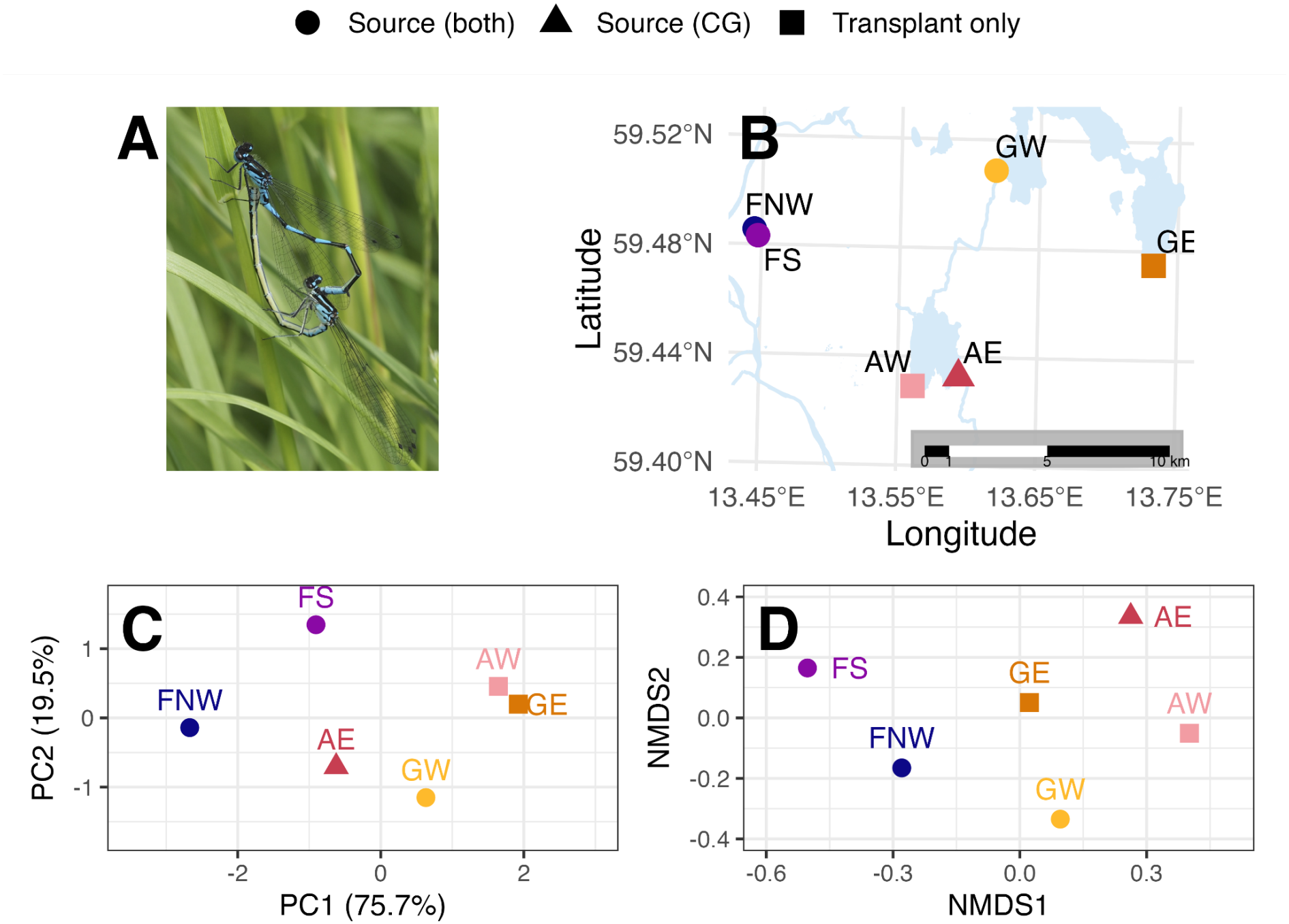
Study system, populations and sites. A) Copulating *C. pulchellum*, photo by Anneli Brändén. B) Map of the field sites and source populations in this study. For the reciprocal transplant experiment, mesocosms with clutches originating from females collected at three source populations (Farsjön S, Farsjön NW and Gapern W, shown as circles) were placed across all six sites. For the common garden experiment, Alstern E served as an additional source population (shown as triangle), and clutches from these four source populations were hatched in the lab. C) PCA of abiotic environmental variables per site. D) NMDS of aquatic community data for each field site collected with emergence traps. Site symbols consistent in B-D show the role of site in the two experiments, circles are source populations used in both experiments, triangle additional source population in common garden, squares transplant-only sites in the field experiment. Field site abbreviations: Alstern E (AE), Alstern W (AW), Farsjön S (FS), Farsjön NW (FNW), Gapern W (GW), Gapern E (GW).

The study was conducted over two field seasons in 2025 and 2026 at six field sites located across three lakes in Värmland, central Sweden (Figure 1b). Each lake had two sites, selected to create combinations spanning different geographic distances (range: 300 m to 16 km), as well as within-lake and between-lake contrasts.

### Field reciprocal transplant experiment

To obtain egg clutches for the field reciprocal transplant experiment, we collected *C. pulchellum* mating pairs (pairs where males had clasped females) using butterfly nets at three source populations (Farsjön S, Farsjön NW and Gapern W; Figure 1b) located across two of the lakes (Gapern and Farsjön) between the 26 May and 19 June 2025. Pairs were placed in separate plastic bottles and transferred to oviposition cups (177 ml square bottle, VWR, Drosophila Bottle, 75813-140) provided with tap water, filter paper (Munktell filter paper, ∅18.5 cm, 1001), and a paper straw to perch on in the laboratory. The cups were maintained at room temperature and checked daily for eggs laid on the filter paper.

Between the 31st of May and the 24th of June 2025, we established 67 mesocosms placed at the six field sites creating a fully crossed 3 × 6 factorial design, with egg clutches from each of the three source populations placed at each of the six mesocosm sites (3-5 replicates per source and site combination; Table S1). To standardize the starting conditions for the experiment, we assembled standardized experimental clutches of 200 eggs per mesocosm. Each experimental clutch consisted of eggs pooled from an average of 1.6 clutches (range: 1–4) originating from the same source population. The mesocosms were either placed at the source population of the clutch (“Home” site and “Home” lake: “Home-Home”), or translocated to another site, either within the same lake or in the other lake (“Home-Away” and “Away-Away”). Together, this design created three different experimental treatments to test the scale of local adaptation in this system: “Home-Home” (N = 12), “Home-Away” (N = 11) and “Away-Away” (N = 44).

The mesocosm cages (W24.5 x D24.5 x H24.5 cm, BugDorm-4222F Insect Rearing Cage, MegaView Science Co. Ltd) were made of mesh with a 170 µm aperture, allowing nutrients and other smaller organisms to pass freely through the net, while retaining the experimental clutch and newly hatched larvae. This design prevented immigration or emigration of damselfly larvae and excluded free passage of larger aquatic predators, except any that were inoculated into the mesocosm during set up. Upon placement of the mesocosms, lake water was allowed to pass through the top opening and was thus not filtered through the mesh sidewalls, permitting an inoculation of a random sample of the aquatic organisms at the site.

The mesocosms remained in the field for 28 days. After this period, their contents were sampled exhaustively following a standardized protocol and transferred into containers and transported to the laboratory, where all remaining damselfly larvae were counted. Mesocosms were found to contain a wide range of invertebrates, including annelids, nematodes, rotifers, microcrustaceans, and some aquatic insects (e.g. ephemeroptera). A randomly selected sample of living larvae per mesocosm (goal 10 larvae from each) was photographed at a fixed distance and magnification to estimate larvae growth. We used imageJ to measure head width from the images, which is a commonly used proxy of overall body size in odonates (Corbet 1999). In total, we obtained 417 larvae head width measures for larval growth analysis (Mean = 7.7, SD = 3.8 larvae per mesocosm).

To test for signs of local adaptation from our data on larvae survival, we fitted quasibinomial generalized linear models (GLMs) to the number of surviving larvae out of the 200 eggs per mesocosm. We assumed quasibinomial error as each outcome (survive to recover at the end, or not) out of 200 represented a single Bernoulli trial, and thus in aggregate there is possibility for dispersion. To analyze larval growth, we log-transformed mean larval head width to meet assumptions of normality and homoscedasticity and used linear models (LMs) weighted by the number of larvae measured per mesocosm. We fitted models with an interaction between source population and mesocosm site to test whether the effect of source population varied with mesocosm site. The significance of the interaction term was evaluated by comparing the interaction model to an additive model with an F-test. In separate models we further tested for overall differences between the three mesocosm treatments (“Home-Home”, “Home-Away” and “Away-Away”).

In addition to mesocosm clutch source, site and treatment, we evaluated other covariates that could explain variation in larval survival and growth. First, we tested for effects of geographical distance between the mesocosm site and clutch source population. Secondly, we tested for effects of mesocosm establishment date as a covariate to account for possible phenological effects. We then assessed the effects of temperature. Because the mesocosms were not all in the field at the exact same time, we used the mean temperature across a centered two-week window within the four-week deployment period for each mesocosm. For three mesocosms, only twelve days of temperature data were available; excluding these did not change results qualitatively. We further tested if survival and growth depended on the difference in mean temperature between the mesocosm site and source population. To evaluate if the direction of temperature difference or the absolute difference in temperature mattered, we also tested the absolute difference. For larvae growth, we additionally tested for associations with the number of surviving larvae per mesocosm to assess potential density dependence and/or variation habitat quality. We mean-centered the covariates prior to analysis, so that coefficients reflect one change in distance, day or temperature.

Importantly, the mesocosm treatments did not differ in the number of clutches per experimental clutch (Poisson generalized linear model likelihood-ratio test: χ^2^ = 0.94, p = 0.63) and the number of clutches per experimental clutch did not have any significant effects on either survival (estimate = 0.06 ± 0.20, p = 0.76) or larval growth (estimate = −0.04 ± 0.03, p = 0.30) and was therefore excluded from the final models.

### Characterizing environmental and phenotypic differences among sites

To characterize environmental variation among the six sites, we quantified water conductivity, pH, and dissolved oxygen and measured surface-water temperature using loggers deployed at the same depth as mesocosms at the beginning of the field season of 2025. We then visualized these differences among sites on scaled abiotic variables (conductivity, pH, dissolved oxygen, mean temperature) using a principal component analysis (PCA; Figure 1c). To test differences in thermal conditions among sites, we modelled mean daily temperature as a function of date and site.

To characterize quantify the local insect community compositions, we placed two 1x1m emergence traps per site (Amphibious Emergence Trap BT2008, MegaView Science Co. Ltd.). The traps were operated in the field the first week of July 2025 and captured all insects emerging from an aquatic larval phase. The collected specimens were sorted into the lowest feasible taxonomic level and pooled per site prior subsequent analysis. To focus on taxa more likely to interact with damselfly larvae, we filtered the data to taxa with at least one aquatic life stage. We explored patterns of similarities in community compositions among sites using nonmetric multidimensional scaling (NMDS) on Bray-Curtis dissimilarity calculated at the order/suborder taxonomic level (Figure 1d).

To assess phenotypic divergence among populations, we compared body size of wild-caught adults across field sites and the two years of data collection. We photographed 774 adult *C. pulchellum* individuals (2025: 201 females, 178 males; 2026: 202 females, 193 males) at a fixed distance and magnification in the lab and measured head width from the photographs using ImageJ. Differences in head width among sites, accounting for sex and year as fixed effects were tested with a linear model.

### Common garden lab experiment

We conducted a common garden experiment in the lab to investigate if, and how clutches from our sites differed in their total hatching success, time to hatching and larval size at hatching at differentially experimentally manipulated temperatures.

From June to the start of July 2026, we captured 207 copulating pairs of *C. pulchellum*. As in 2025, adults were photographed for morphometrical measurements, and females were put for egg-laying in the lab. Females were caught at all sites but Gapern E, however we also excluded Alstern W because we only obtained one clutch from this site. Clutches with more than 45 eggs were split into three experimental groups by cutting the paper into an as even distribution number of eggs per experimental clutch as possible. We photographed the divided clutches for later egg counting before putting them into separate plastic cups (9 cl) with 30 ml water prepared to a conductivity of 50 μS cm^−1^, reflecting the typical lake water conditions in the study region.

The experimental clutches were maintained at three different temperature treatments: low (16 °C), medium (21 °C), and high (26 °C). These temperatures were selected to reflect relatively cool, typical and unusually high summer water conditions within the study area. Clutches were kept under s 16:8 h light:dark light regime, reflecting average light conditions in the field. The clutches were checked daily for hatching larvae, and new hatchings were pipetted out and counted. For each day with new hatchlings, approximately 10 randomly selected larvae from each experimental clutch were photographed under a microscope for head width measure. We measured a total of 3,272 larvae head widths, with a mean of 19 measured larvae per experimental clutch. After seven days past the final hatching event, any clutches with remaining unhatched eggs were removed from the temperature experiment. In total, we obtained 56 clutches split into each of the three treatments after excluding one clutch with extremely low hatching success at all three temperature treatments (N clutches per site range 6 to 21, mean 14; Table S2). Mean clutch size was 143 (range 47 to 353), and clutch sizes did not differ among sites (ANOVA: F_3,52_ = 0.28, P = 0.843).

To test if clutches from different source populations differed in their total hatching success at different temperature treatments, we used a binomial generalized linear mixed model (GLMM). The model included temperature treatment (“low”, “medium” and “high”), source population and their interaction. Clutch ID was included as a random effect to account for non-independence of eggs within the same clutch. The model was tested including and excluding six clutches from the high temperature-treatment that were potentially affected by a temporary incubator malfunction in the beginning of the experiment to test if this affected the results.

Hatching curves, which include information on the timing of hatching, were analyzed using mixed-effects Cox proportional hazard models. Days to hatching was modelled as a function of source population, temperature treatment and their interaction, clutch ID as a random effect. Eggs that failed to hatch were assigned a 0 and right censored. Different aspects of the hatching curves, such as time to reach 10% and 90% of total hatching and hatching synchrony (t90 – t10) were further assessed with LMMs, with Clutch ID as random effect.

To test for differences in larval size at hatching among source populations and temperature treatments, we modelled mean head width per experimental clutch as a function of source population, temperature treatment, and their interaction as fixed effects, with clutch ID as a random effect. The non-significant interaction was removed, and the final model included only the main effects. Finally, to test if thermal responses in total hatching success and larval size varied with source population temperature, we fitted models in which source population was replaced with its the mean temperature.

### Data and statistical analysis

All statistical analyses and data visualizations were conducted in R version 4.4.1(R Core Team 2024), primarily using the R-packages tidyverse (Wickham *et al*. 2019), vegan (Oksanen *et al*. 2020), lme4 (Bates *et al*. 2015), coxme (Therneau 2024), and emmeans (Lenth & Piaskowski 2026). We used Type-II or Type-III ANOVA to test for significant fixed effects and interactions.

## Results

### FIELD TRANSPLANT EXPERIMENT

#### Evidence for local adaptation

We recovered damselfly larvae in 57 out of the 67 mesocosms after the 28 days in the field (Figure S1). Only one of the mesocosms located within its “home” lake had zero survivors, and all mesocosms at their “home” site contained surviving larvae. Mean number of surviving larvae within a mesocosm was 12.5 (6.3%), and 14.7 (7.4%) after excluding the 10 mesocosms with zero survivors.

Mesocosms placed at the site of its source population of the experimental clutch (“Home-Home”), had higher overall survival compared to mesocosms with clutches translocated within lake (“Home-Away”; estimate = –1.10 ± 0.48 SE, t = – 2.30, p = 0.025; Figure 2a; Table S3) and to a different lake (“Away-Away”; estimate = –1.06 ± 0.32 SE, t = –3.33, p = 0.001; Figure 2a; Table S3). Overall, survival in mesocosms at the clutch source population was approximately 2.7 times higher than in the other two treatments. In contrast, larval growth did not differ between mesocosm treatments (ANOVA: F_2,51_ = 0.78, p = 0.46; Figure 2c), despite the pattern being similar to that of survival across treatment categories.

**Figure 2.**
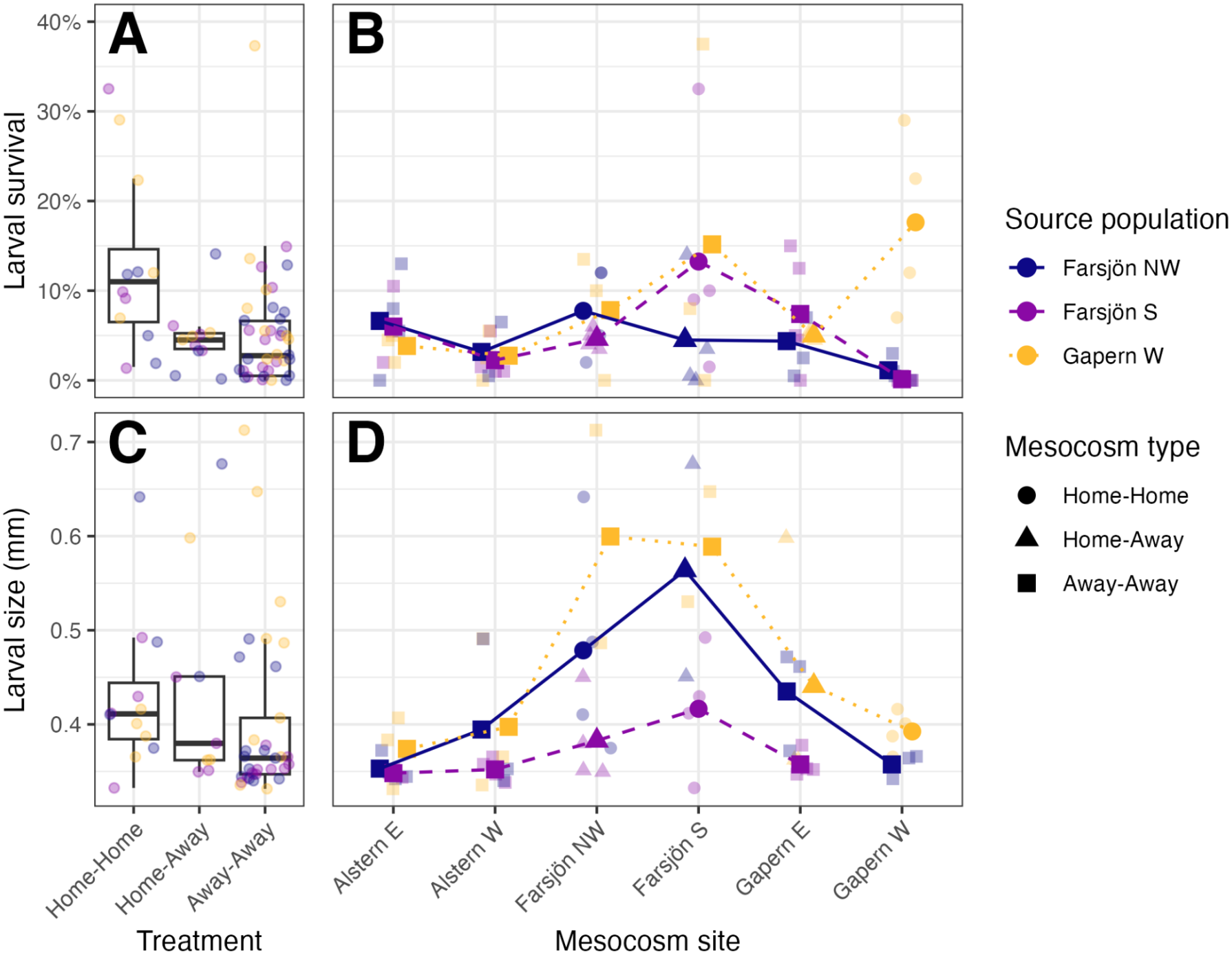
Larval survival and size (head width in mm). Boxplots showing the (A) survival percentage and (C) mean damselfly larvae size (head width in mm) at the three mesocosm treatments. Reaction norms of (B) survival and (D) larval size across the six mesocosm sites for the three source populations (blue, solid = Farsjön NW; purple, dashed = Farsjön S; yellow, dotted = Gapern W). Semitransparent points show raw mesocosm values. Point shape in B and D denotes mesocosm treatment type (“Home-Home” circles; “Home-Away” triangles; “Away-Away” squares).

Survival across mesocosm sites varied among source populations, evidenced by crossing reaction norms and a significant source population × mesocosm site interaction (F_10,49_ = 2.55, p = 0.014; Figure 2b). This pattern was mainly driven by site specific variation in survival, with each source population exhibiting highest survival when in a mesocosm placed at the source site (Table S4; Figure 2b). There were no significant main effects of mesocosm site (F_5,59_ = 1.06, p = 0.394), or source population (F_2,64_ = 0.27, p = 0.768). In contrast to larval survival, variation in larval growth did not indicate local context-dependent growth, as the source × site interaction was non-significant (F = 0.738, p = 0.672; Figure 2d). Instead, larval growth varied with the main effects of mesocosm site (F_5,46_ = 9.07, p < 0.001), and population source (F_2,46_ = 9.60, p < 0.001), resulting in largely parallel reaction norms across source populations (Table S5; Figure 2d). Larvae grew the largest at the two Farsjön sites, and clutches originating from Gapern W generally produced the largest larvae out of the three source populations.

Larval growth increased slightly with increasing number of surviving larvae in mesocosm; however, after accounting for heteroscedasticity using HC3 robust standard errors, this effect was weak and non-significant (estimate = 0.004 ± 0.004 SE on the log scale, p = 0.27; Table S6).

### Abiotic drivers of survival and growth in mesocosms

Geographic distance between mesocosm site and source population showed a weak, non-significant negative association with larvae survival (estimate = −0.29 ± 0.15 SE, p = 0.061), and no effect when included with mesocosm treatment as covariate (p = 0.44; Table S7), while the effect of mesocosm treatment remained. The geographic distance had no detectable effect on larval growth, either when tested alone (p = 0.86), or after accounting for mesocosm treatment (p = 0.23).

Mesocosm establishment date was not significantly associated with larval survival (p = 0.38) but was positively associated with larval growth (estimate = 0.02 ± 0.003 SE, p = 0.001). The inclusion of date as a covariate did not alter the non-significant effects of mesocosm treatment on larval growth (Table S8).

The mesocosm sites varied in surface water temperatures, with sites at lake Farsjön having higher mean daily temperatures (Figure S2). The mean mesocosm temperature was not associated with larval survival (estimate = 0.20 ± 0.18 SE, p = 0.275; Table S9), but higher temperatures were associated with larger larvae (estimate = 0.188 ± 0.030 on the log scale, p < 0.001; Table S10).

The difference in mean temperature between source and mesocosm sites had positive effects on both larval survival (estimate = 0.305 ± 0.11 SE; p = 0.008; Table S11; Figure 3a) and growth (estimate = 0.108 ± 0.021, p > 0.001; Table S12; Figure 3b). A 1 °C increase difference corresponded to a 36 % increase in the odds of survival and 11% larger larvae. However, after excluding one outlier, the association between temperature difference and survival disappeared (estimate = 0.135 ± 0.121 SE, P = 0.269; Table S13), while the strength of the effect on growth remained (estimate = 0.092 ± 0.22 SE, p <0.001; Table S14).

**Figure 3.**
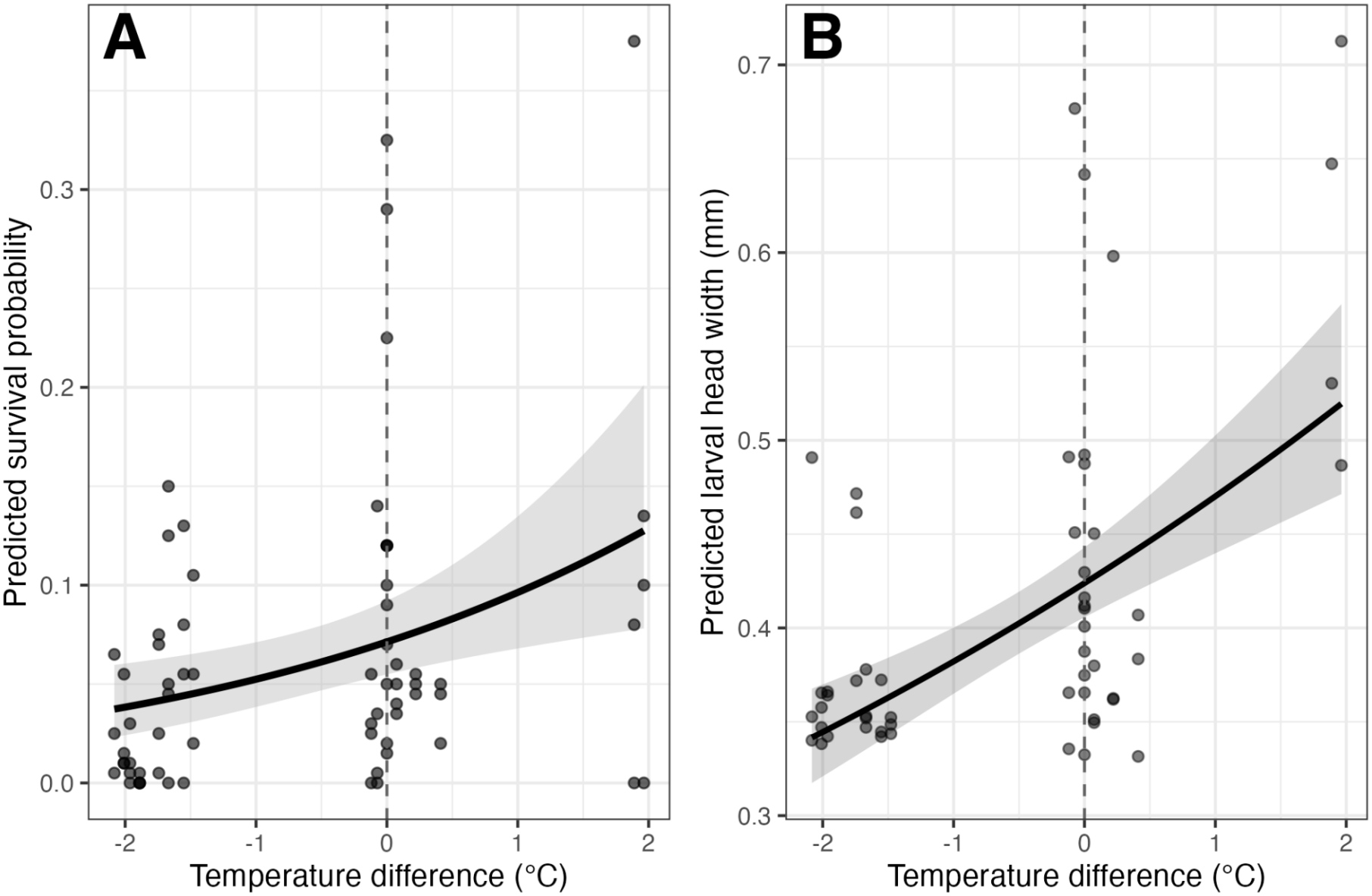
Effects of temperature difference between source population and mesocosm site. A) Larval survival probability, B) larval growth (modelled as log head width, plotted on true scale, mm), predicted effects plotted as solid lines with shaded 95% confidence intervals. Points show raw data per mesocosm. Positive temperature differences on the x-axis reflect warmer mean temperatures at mesocosm site than at source population. The dashed vertical line indicates mesocosms placed at the source population of the clutch.

### ENVIRONMENTAL AND PHENOTYPIC DIFFERENCES AMONG SITES

We collected a total of 12,425 individual arthropods from the emergence traps that were further taxonomically classified. After filtering out taxa with no aquatic life stage, 9,141 arthropods remained. All sites were strongly dominated by Diptera, and 90% of the individuals belonged to the dipteran suborder Nematocera (Figure S2). NMDS based on Bray-Curtis dissimilarity on the community data suggested partial separation of sites by lake identity along NMDS1 (Figure 1c).

Although the lakes showed considerable overlap in their abiotic environments, the PCA of abiotic environmental variables indicated some separation of lakes along PC1 (Figure 2d). This axis represented a gradient from warmer sites with higher conductivity to cooler sites with higher dissolved oxygen and pH (Table S15). Notably, the mean daily water temperature differed significantly among sites (site: F_5,197_ = 25.06, *p* < 0.001). While temperatures did not differ significantly within lakes, the sites at Farsjön were consistently warmer than at Gapern and Alstern (all post hoc comparisons p < 0.002; Table S16; Figure S3).

Adult head widths of wild-caught individuals differed significantly among sites (F_3,768_ = 28.15, p < 0.001; Table S17; Figure S4). Individual adults captured at Gapern W (3.851 ± 0.007 SE) and Alstern E (3.854 ± 0.011 SE) were significantly larger than individuals from Farsjön NW (3.781 ± 0.008 SE) and Farsjön S (3.783 ± 0.006 SE), with no significant differences detected within the groups (Tukey-adjusted comparisons, Table S18).

### COMMON GARDEN LAB EXPERIMENT

#### Hatching success

Source populations differed in their response to temperature, resulting in differences in hatching success and hatching dynamics across temperature treatments. Hatching success was overall high; the mean hatching success was 89.6 % (SD = 12.2 %) across all clutches. The effect of temperature on total hatching success differed among clutches of different sources (Treatment × Source, χ^2^ = 21.43, df = 6, p = 0.002). This interaction was driven primarily by variation within the high-temperature treatment (Figure 4a), and remained significant after excluding six clutches from the high temperature-treatment that were potentially affected by incubator malfunction in the beginning of the experiment (Treatment × Source, χ^2^ = 30.4, df = 6, p < 0.005). However, we found no evidence that hatching success across temperature treatments depended on the thermal conditions at the source population (Mean temperature source × Treatment, p > 0.05).

**Figure 4.**
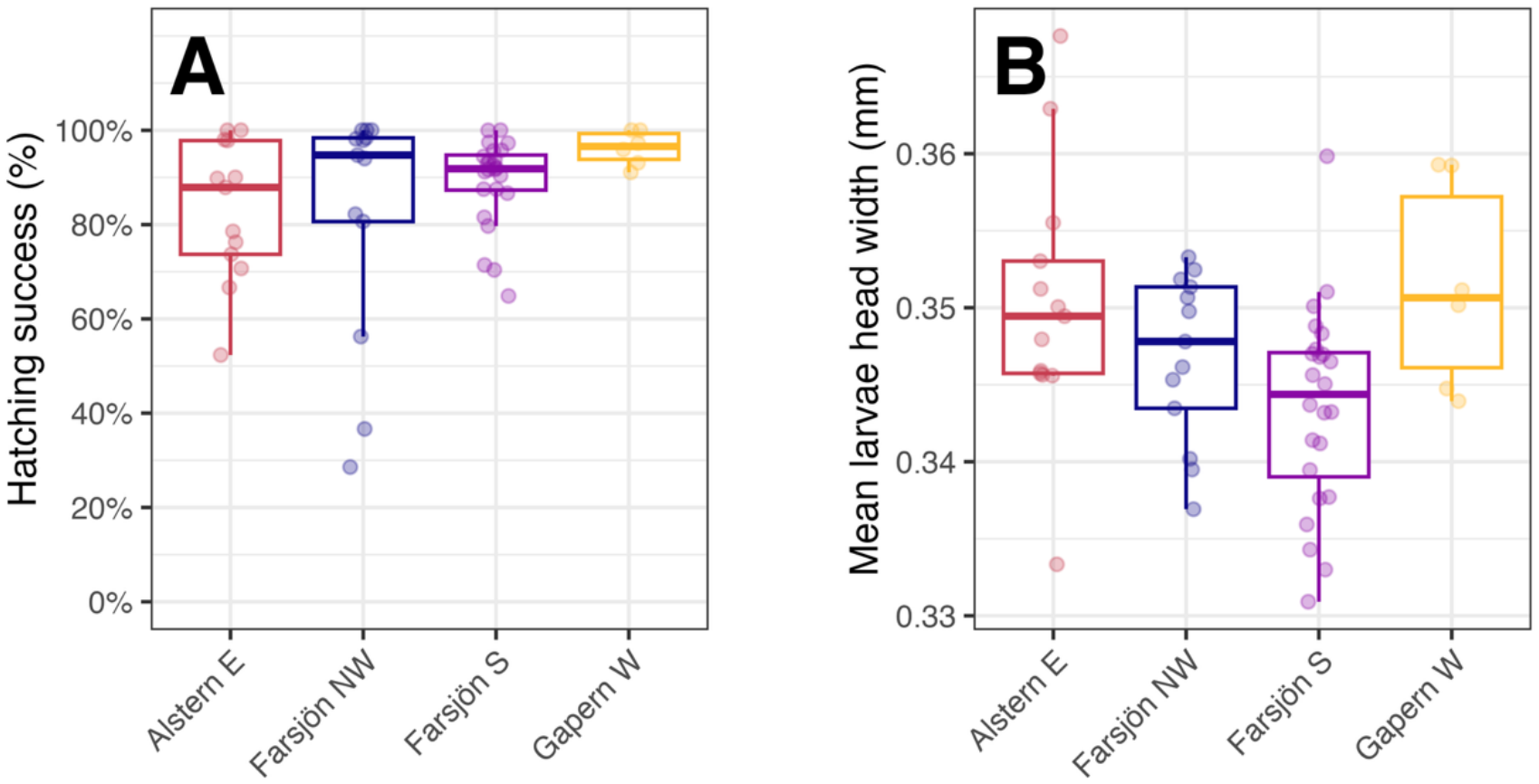
Hatching success and body size of larvae common garden experiment. A) Boxplots of total hatching success, and B) mean larval head width in mm at hatching for each source population at the high-temperature treatment. Points show data per experimental clutch.

The hatching dynamics further differed among clutch source populations across temperature treatments (mixed-effects Cox model Treatment × Source, χ^2^ = 114.24, df = 6, p < 0.001; Figure S5). In contrast, time to reach 10% or 90 % of total hatching nor hatching synchrony (t90 – t10) were not affected by the interaction of temperature treatment and clutch source population (LMMs, all Treatment × Source, p > 0.05). Treatment strongly influenced hatching phenology, affecting timing of hatching and synchrony (all p < 0.001), with higher temperatures resulting in earlier overall hatching (Figure S5).

### Larvae size at hatching

Larval size at hatching differed among source populations (F_3,52_ = 5.00, p = 0.004, high-temperature treatment Figure 4b) and temperature treatments (F_2,110_ = 15.22, p < 0.001). Source differences were driven by larger larvae from Alstern E and Gapern W compared to Farsjön S (Tukey-adjusted p = 0.013 and 0.023, respectively), whereas all other source contrasts were non-significant. Across source populations, larvae hatched at the low temperature treatment were smaller than those from both the medium and high-temperature treatment (both p < 0.001), while larval size did not differ between the medium and high temperature treatments (p > 0.9; Figure S6). Differences in estimated marginal means among source populations were greater than among the three temperature treatments (2.6 % versus 1.5% difference). We detected no significant interaction between source population and temperature treatment (p > 0.05), nor the mean water temperature at source population and temperature treatment (p > 0.05).

## Discussion

In this study, we found fine-scale local adaptation in damselfly populations within and between three nearby lakes. In a field reciprocal transplant experiment, we identified a clear home-advantage, with a nearly threefold survival advantage for larvae in mesocosms at their home site compared to transplanted elsewhere. Notably, this was true also for within-lake transfers separated by only a few hundred meters, distances well within the dispersal kernel for related damselfly species (Rouquette & Thompson 2007; Watts *et al*. 2004). Together, this demonstrates that local adaptation can evolve over surprisingly fine spatial scales.

Beyond the clear home-advantage for survival in the field, we also observed that mesocosms at sites with higher average temperature than those of their source population tended to show increased larval survival and growth, although the former effect was dependent on inclusion of an outlier. To understand the potential role of temperature as an abiotic driver of performance differences among source populations, we conducted a common garden experiment in the laboratory. Source populations differed in their temperature-specific hatching success and curves. However, we found no evidence for such differences in more specific tests of hatching dynamics. The differences in hatching curves across temperature treatments and source populations likely reflects a combination of aspects of the temporal hatching pattern. Notably, the variation in total hatching success was largely driven by variation among sites within the high temperature treatment. Divergence among populations in the common garden experiment thus only emerged under the most extreme temperature conditions, at temperatures only occasionally reached in the field at the end of the season. Contrary to our prediction, we did not find any indication that populations originating from sites with higher water temperatures performed better at the higher temperature treatment. This contradicts a recent study in another insect, *Drosophila melanogaster*, demonstrating that thermal performance of populations across a smaller-geographic scale was associated with climate at the source population (Walter *et al*. 2026). This also suggest that temperature variation alone cannot explain the home field survival advantage we found in our reciprocal transplant experiment.

Mean hatching success in the common garden experiment was high, close to 90%, whereas the number of larvae retrieved from mesocosm in the field was substantially lower. Consequently, while the common garden experiment primarily assessed hatching success, the field experiment likely primarily captured variation in larval survival after hatching. The observed home-site advantage in the field experiment is therefore unlikely to be explained by hatching success, but rather a result of processes affecting survival post-hatching. Because larger predators were excluded from entering the mesocosms, differences in survival among mesocosms were likely shaped by differences in community composition at the initial inoculation as well as differences in invertebrate and macroinvertebrate prey. Such differences may have influenced predation pressure from smaller predators, prey availability and opportunities for cannibalism. Regardless of the mechanisms driving variation in mesocosm survival, our results suggest that larvae performed better when developing at their natal site.

In contrast to survival, larval growth showed no evidence of local adaptation in the field experiment, as growth was unaffected by mesocosm treatment and source populations exhibited relatively similar responses across mesocosm sites. This suggests that the ecological factors influencing larval survival differ from those affecting growth. Instead, variation in growth was driven by differences among source populations and mesocosm sites. Larval size was consistently largest for larvae hatched at mesocosms at the two Farsjön sites, which were characterized as having the warmest water temperatures, indicating temperature, as expected, to be a likely driver of among-site variation in larval growth. This result is consistent with previous work showing positive associations between temperature growth patterns (Nilsson-Örtman *et al*. 2014; Van Doorslaer & Stoks 2005). It also aligns with our common garden experiment, where eggs hatched as larger nymphs under the medium and high treatment than under the low-temperature treatment.

Although conducted in different years and under different experimental settings, both our experiments revealed consistent differences in body size among populations that suggest divergence among populations. Larvae from Gapern W were consistently among the largest, and Farsjön S were among the smallest. Head widths of adults collected in the field both years followed the same pattern. Notably, clutches transplanted to mesocosms at Gapern W from other source populations did not display increased larval growth. This suggests that difference in body size among populations is already present early in early life stages and is maintained beyond hatching and when reared in a common environment. The persistence of these differences across experimental contexts suggests consistent (genetic) differentiation across populations. Moreover, although larvae hatched under the cold treatment were smaller than the two warmer temperature treatments, differences among source populations in hatching size were larger than the among temperature treatments. Intrinsic, potentially genetic, differences among populations may therefore be more important than short-term thermal effects in shaping larval size at hatching in this system. Furthermore, our results suggest there is limited evidence that the populations differed in their plastic responses to temperature during the embryonic development.

Thus, our results suggest a dual role for abiotic factors such as temperature, along with biotic factors such as community composition, in contributing to adaptive divergence among *C. pulchellum* populations. Indeed, our ordination of invertebrate community data collected at our mesocosm sites indicates a clear demarcation between lakes separated on the first multivariate axis, while populations within lakes separate on the second axis based on their east/west position within a lake. This is consistent with a role for abiotic environmental effects (which likely drive persistent differences in biotic effects associated with the longitudinal position within a lake) along with lake-wide affects species relative abundance.

Several mechanisms could contribute to help explain how differentiation among populations can be maintained on fine spatial scales, despite the homogenizing effects of gene flow (Urban *et al*. 2020). In damselflies, the aquatic habitat where eggs hatch and larvae develop represents the local environment where individuals spend the majority of their life cycle and acquire most of their lifetime resources. Consequently, strong selection for phenotypes matching the local environment may favor local adaptation. Additionally, habitat choice by adults could influence offspring performance if females choose to lay eggs at sites where they are locally adapted (Edelaar *et al*. 2008). In related damselfly species, it has recently been shown that predator-mediated selection can generate patterns consistent with local adaptation (Gómez-Llano *et al*. 2026). The consistent difference in body sizes among populations across life stages observed in our study further suggest persistent populations differentiation that likely affect larval interactions, and survival. Body size differences among adults could also contribute to assortative mating (Crespi 1989; Jiang, Bolnick & Kirkpatrick 2013), resulting in local adaptation. These mechanisms are non-exclusive, and could likely interact, for example selection and habitat choice. It is likely that several mechanisms may act to maintain the fine-scale differentiation we observe in this system.

Previous studies suggest that local adaptation can be found on remarkably fine geographic scales, however evidence and possible mechanisms remain mixed across taxa. For example, differences in local predation pressures among nearby salamander populations have been shown to promote strong adaptive divergence and different foraging strategies, despite gene flow among populations (Urban 2007; Urban & Richardson 2015). More recently, Walter et al. 2026 reported evidence of thermal local adaptation in *D. melanogaster* populations across a small geographic scale. In contrast, Learmonth *et al*. 2026 found no evidence of local adaptation in winter moths in a transplant experiment among trees in the same woodland. This was surprising, as previous studies had suggested environmental heterogeneity among individual trees may generate divergent selection and promote local adaptation. Compared to this system, the populations in our study only experienced subtle differences in biotic and abiotic conditions. More broadly, many studies on local adaptation on “fine” or “small” geographic scales have often focused on populations separated by distances that are still well beyond the estimated dispersal kernel of the focal species, even if not on divergent ends of the entire species range. Consequently, the strong home-advantage detected in our field experiment becomes particularly noteworthy, suggesting that local adaptation can not only evolve at fine spatial scales, but also under modest environmental differentiation among populations.

## Acknowledgements

We thank Viktor Nilsson-Örtman and Iain Moodie for discussion and advice. Funding was provided by Formas (grant no. 2021-01096), the Swedish Research Council (Vetenskapsrådet grant no. 2024-04599), and KK-stiftelsen (grant no. 2024STG).

