## Supplementary information for "Fine-scale local adaptation in a damselfly"

### Supplementary information *Fine-scale local adaptation in a damselfly*

#### TABLES

**Table S1. Experimental design reciprocal translocation experiment.** The number of replicate mesocosms for each source and mesocosm site combination.

| Source population | Mesocosm site | Lake category | Site category | Treatment category | N |
|---|---|---|---|---|---|
| Farsjön NW | Alstern E | Away | Away | Away-Away | **4** |
| Farsjön NW | Alstern W | Away | Away | Away-Away | **3** |
| Farsjön NW | Gapern E | Away | Away | Away-Away | **4** |
| Farsjön NW | Gapern W | Away | Away | Away-Away | **4** |
| Farsjön NW | Farsjön S | Home | Away | Home-Away | **4** |
| Farsjön NW | Farsjön NW | Home | Home | Home-Home | **4** |
| Farsjön S | Alstern E | Away | Away | Away-Away | **3** |
| Farsjön S | Alstern W | Away | Away | Away-Away | **4** |
| Farsjön S | Gapern E | Away | Away | Away-Away | **5** |
| Farsjön S | Gapern W | Away | Away | Away-Away | **4** |
| Farsjön S | Farsjön NW | Home | Away | Home-Away | **4** |
| Farsjön S | Farsjön S | Home | Home | Home-Home | **4** |
| Gapern W | Alstern E | Away | Away | Away-Away | **3** |
| Gapern W | Alstern W | Away | Away | Away-Away | **4** |
| Gapern W | Farsjön NW | Away | Away | Away-Away | **3** |
| Gapern W | Farsjön S | Away | Away | Away-Away | **3** |
| Gapern W | Gapern E | Home | Away | Home-Away | **3** |
| Gapern W | Gapern W | Home | Home | Home-Home | **4** |

**Table S2. Overview clutch sizes per source population in common garden experiment.** Min, max and mean clutch size and N clutches split.

| Source population | Min | Mean | Max | N |
|---|---:|---:|---:|---:|
| Alstern E | 47 | 129 | 247 | 13 |
| Farsjön NW | 50 | 144 | 303 | 13 |
| Farsjön S | 48 | 145 | 313 | 24 |
| Gapern W | 99 | 162 | 353 | 6 |

**Table S3. Results of a quasibinomial generalized linear model testing the effect of mesocosm treatment on larval survival (alive vs. dead).** Model coefficients are reported on the log-odds scale (due to the (quasi)binomial generalized linear model), with negative estimates indicating lower survival relative to the Home–Home treatment.

| Predictor | Estimate | SE | t | p |
|---|---:|---:|---:|:---|
| Intercept (Home–Home) | -1.912 | 0.247 | -7.73 | <0.001 |
| Home–Away | -1.101 | 0.479 | -2.30 | 0.025 |
| Away–Away | -1.061 | 0.319 | -3.33 | 0.001 |

**Table S4. Results of a quasibinomial generalized linear model testing the effect of source population * mesocosm site on larval survival (alive vs. dead).** Model coefficients are reported on the log-odds scale (due to the (quasi)binomial generalized linear model), with negative estimates indicating lower survival relative to Source Farsjön NW at Alstern E (Intercept).

| Predictor | Estimate | SE | t | p |
|---|---:|---:|---:|---|
| (Intercept) | -2.646 | 0.463 | -5.71 | <0.001 |
| SOURCE_POPFarsjön S | -0.106 | 0.727 | -0.15 | 0.885 |
| SOURCE_POPGapern W | -0.577 | 0.833 | -0.69 | 0.492 |
| SITEAlstern W | -0.775 | 0.890 | -0.87 | 0.388 |
| SITEFarsjön NW | 0.169 | 0.632 | 0.27 | 0.79 |
| SITEFarsjön S | -0.409 | 0.723 | -0.57 | 0.574 |
| SITEGapern E | -0.439 | 0.729 | -0.60 | 0.55 |
| SITEGapern W | -1.830 | 1.186 | -1.54 | 0.129 |
| SOURCE_POPFarsjön S:SITEAlstern W | -0.245 | 1.307 | -0.19 | 0.852 |
| SOURCE_POPGapern W:SITEAlstern W | 0.431 | 1.329 | 0.32 | 0.747 |
| SOURCE_POPFarsjön S:SITEFarsjön NW | -0.444 | 1.007 | -0.44 | 0.661 |
| SOURCE_POPGapern W:SITEFarsjön NW | 0.588 | 1.061 | 0.55 | 0.582 |
| SOURCE_POPFarsjön S:SITEFarsjön S | 1.282 | 0.976 | 1.31 | 0.195 |
| SOURCE_POPGapern W:SITEFarsjön S | 1.910 | 1.068 | 1.79 | 0.08 |
| SOURCE_POPFarsjön S:SITEGapern E | 0.663 | 1.000 | 0.66 | 0.51 |
| SOURCE_POPGapern W:SITEGapern E | 0.717 | 1.176 | 0.61 | 0.545 |
| SOURCE_POPFarsjön S:SITEGapern W | -2.102 | 3.514 | -0.60 | 0.553 |
| SOURCE_POPGapern W:SITEGapern W | 3.511 | 1.406 | 2.50 | 0.016 |

**Table S5. Results of a linear model population source + mesocosm site (interaction NS) on larval growth (log-transformed mean head width).** Intercept is source Farsjön NW at mesocosm site Alstern E.

| Predictor | Estimate | std.error | statistic | p.value |
| --- | ---: | ---: | ---: | ---: |
| Intercept | -1.01 | 0.05 | -20.39 | <0.001 |
| SOURCE_POPFarsjön S | -0.13 | 0.05 | -2.62 | 0.01 |
| SOURCE_POPGapern W | 0.09 | 0.05 | 1.86 | 0.07 |
| SITEAlstern W | -0.02 | 0.07 | -0.25 | 0.81 |
| SITEFarsjön NW | 0.22 | 0.06 | 3.57 | 0.00 |
| SITEFarsjön S | 0.34 | 0.06 | 5.26 | 0.00 |
| SITEGapern E | 0.09 | 0.06 | 1.45 | 0.16 |
| SITEGapern W | -0.01 | 0.07 | -0.15 | 0.88 |

**Table S6. Results of linear model with HC3 robust standard error testing mescosm treatment and the number of survivors in mesocosm (centered) on larval growth (log-transformed mean head width).**

| Predictor | Estimate | SE | t | p |
| --- | ---: | ---: | ---: | :--- |
| Intercept | 0.3346 | 0.0609 | 5.49 | <0.001 |
| N survivors (centered) | 0.0040 | 0.0036 | 1.12 | 0.269 |
| Home–Away | 0.0564 | 0.1008 | 0.56 | 0.578 |
| Away–Away | -0.0243 | 0.0814 | -0.30 | 0.767 |

**Table S7. Results of a quasibinomial generalized linear model testing the effect of mesocosm treatment and geographic distance source population to mesocosm site (centered) on larval survival (alive vs. dead).**

| Predictor | Estimate | SE | t | p |
|---|---:|---:|---:|---:|
| Intercept (Home–Home, mean distance) | -1.551 | 0.528 | -2.94 | 0.005 |
| Home–Away | -1.220 | 0.514 | -2.37 | 0.021 |
| Away–Away | -1.591 | 0.765 | -2.08 | 0.042 |
| distance_c | 0.000 | 0.000 | 0.78 | 0.441 |

**Table S8. Results of a linear model mesocosm treatment and establishment date on larval growth (log-transformed mean head width).**

| Predictor | Estimate | SE | t | p |
|---|---:|---:|---:|:---|
| Intercept (Home–Home, mean date) | -0.861 | 0.045 | -18.94 | <0.001 |
| Home–Away | -0.003 | 0.072 | -0.04 | 0.968 |
| Away–Away | -0.072 | 0.056 | -1.29 | 0.202 |
| Mesocom start date (centered) | 0.012 | 0.003 | 3.40 | 0.001 |

**Table S9. Results of a quasibinomial generalized linear model of mesocosm treatment and mesocosm mean temperature mid two-week window (centered around its mean) on larval survival.**

| Predictor | Estimate | SE | t | p |
|---|---:|---:|---:|:---|
| Intercept (Home–Home, mean temperature) | -2.038 | 0.266 | -7.65 | <0.001 |
| Home–Away | -1.135 | 0.456 | -2.49 | 0.015 |
| Away–Away | -0.875 | 0.348 | -2.51 | 0.015 |
| Site mean temperature °C (centered) | 0.200 | 0.181 | 1.10 | 0.275 |

**Table S10. Effects of mesocosm treatment and mesocosm mean temperature mid two-week window (centered around its mean) on larval growth log(head width).**

| Predictor | Estimate | SE | t | p |
| --- | ---: | ---: | ---: | --- |
| Intercept (Home–Home, mean temperature) | -0.907 | 0.045 | -20.05 | <0.001 |
| Home–Away | -0.046 | 0.070 | -0.65 | 0.517 |
| Away–Away | 0.005 | 0.057 | 0.08 | 0.937 |
| Site mean temperature °C (centered) | 0.118 | 0.030 | 4.00 | <0.001 |

**Table S11. Results of a quasibinomial generalized linear model of mesocosm treatment and difference temperature °C source and site on larval survival.**

| Predictor | Estimate | SE | t | p |
| --- | ---: | ---: | ---: | --- |
| Intercept (Home–Home, mean temp diff) | -1.912 | 0.218 | -8.77 | <0.001 |
| Home–Away | -1.120 | 0.422 | -2.65 | 0.01 |
| Away–Away | -0.849 | 0.285 | -2.98 | 0.004 |
| Temperature °C difference source and site | 0.305 | 0.111 | 2.74 | 0.008 |

**Table S12. Effects of mesocosm treatment and difference temperature °C source and site on larval growth log(head width).**

| Predictor | Estimate | SE | t | p |
| --- | ---: | ---: | ---: | --- |
| Intercept (Home–Home, mean tempdiff) | -0.863 | 0.041 | -21.30 | <0.001 |
| Home–Away | -0.020 | 0.064 | -0.31 | 0.757 |
| Away–Away | 0.019 | 0.052 | 0.37 | 0.712 |
| Difference temperature °C source and site | 0.108 | 0.021 | 5.24 | <0.001 |

**Table S13. Results of a quasibinomial generalized linear model of mesocosm treatment and difference temperature °C source and site on larval survival, excluding the extreme mesocosm 53.**

| Predictor | Estimate | SE | t | p |
|---|---:|---:|---:|---|
| Intercept (Home–Home, mean temp diff) | -1.912 | 0.195 | -9.82 | <0.001 |
| Home–Away | -1.110 | 0.377 | -2.95 | 0.005 |
| Away–Away | -1.112 | 0.279 | -3.99 | <0.001 |
| Temperature °C difference source and site | 0.135 | 0.121 | 1.11 | 0.269 |

**Table S14. Effects of mesocosm treatment and difference temperature °C source and site on larval growth log(head width), excluding the extreme mesocosm 53.**

| Predictor | Estimate | SE | t | p |
|---|---:|---:|---:|---|
| Intercept (Home–Home, mean temp diff) | -0.863 | 0.040 | -21.70 | <0.001 |
| Home–Away | -0.018 | 0.063 | -0.29 | 0.771 |
| Away–Away | -0.005 | 0.053 | -0.09 | 0.926 |
| Temperature °C difference source and site | 0.092 | 0.022 | 4.13 | <0.001 |

**Table S15. Loadings of abiotic variables on the first two principal components.**

| Variable | PC1 | PC2 |
|---|---:|---:|
| meantempSite | -0.487 | 0.532 |
| pH | 0.470 | 0.609 |
| Conductivity | -0.515 | 0.446 |
| Oxygen_mgperL | 0.526 | 0.384 |

**Table S16. Pairwise comparisons of mean temperature among sites, estimates reflect the difference in temperature between contrasts, with a positive value reflecting higher temperature in the first of the two sites, and a negative value reflecting a lower temperature.**

| contrast | ContrastType | Estimate | SE | t-value | P-valueAdj |
|---|---|---|---|---|---|
| Alstern E - Farsjön NW | Between lakes | -1.553 | 0.267 | -5.81 | < 0.001 |
| Alstern E - Farsjön S | Between lakes | -1.479 | 0.267 | -5.53 | < 0.001 |
| Alstern E - Gapern E | Between lakes | 0.190 | 0.267 | 0.71 | 0.980 |
| Alstern E - Gapern W | Between lakes | 0.410 | 0.267 | 1.53 | 0.642 |
| Alstern W - Farsjön NW | Between lakes | -2.083 | 0.267 | -7.79 | < 0.001 |
| Alstern W - Farsjön S | Between lakes | -2.009 | 0.267 | -7.51 | < 0.001 |
| Alstern W - Gapern E | Between lakes | -0.340 | 0.267 | -1.27 | 0.801 |
| Alstern W - Gapern W | Between lakes | -0.120 | 0.267 | -0.45 | 0.998 |
| Farsjön NW - Gapern E | Between lakes | 1.743 | 0.267 | 6.52 | < 0.001 |
| Farsjön NW - Gapern W | Between lakes | 1.963 | 0.267 | 7.34 | < 0.001 |
| Farsjön S - Gapern E | Between lakes | 1.669 | 0.267 | 6.24 | < 0.001 |
| Farsjön S - Gapern W | Between lakes | 1.889 | 0.267 | 7.06 | < 0.001 |
| Alstern E - Alstern W | Within lake | 0.530 | 0.267 | 1.98 | 0.357 |
| Farsjön NW - Farsjön S | Within lake | 0.074 | 0.267 | 0.28 | 1.000 |
| Gapern E - Gapern W | Within lake | 0.220 | 0.267 | 0.82 | 0.963 |

**Table S17. Anova II table model testing adult head width as a function of source population, sex and year of collection.**

| Term | Sum Sq | Df | F | p |
|---|---|---|---|---|
| Source population | 0.896 | 3 | 28.147 | $p < 0.001$ |
| SEX | 0.102 | 1 | 9.661 | 0.002 |
| Year | 0.349 | 1 | 32.859 | $p < 0.001$ |

**Table 18. Estimated marginal means and SE head widths adult *C pulchellum* per source population.** Groups indicate significant post-hoc group comparisons.

| Source population | Mean | SE | Lower 95% CI | Upper 95% CI | Group |
|---|---|---|---|---|---|
| Farsjön NW | 3.781 | 0.008 | 3.762 | 3.801 | a |
| Farsjön S | 3.783 | 0.006 | 3.767 | 3.799 | a |
| Gapern W | 3.851 | 0.007 | 3.834 | 3.867 | b |
| Alstern E | 3.854 | 0.011 | 3.826 | 3.882 | b |

### FIGURES

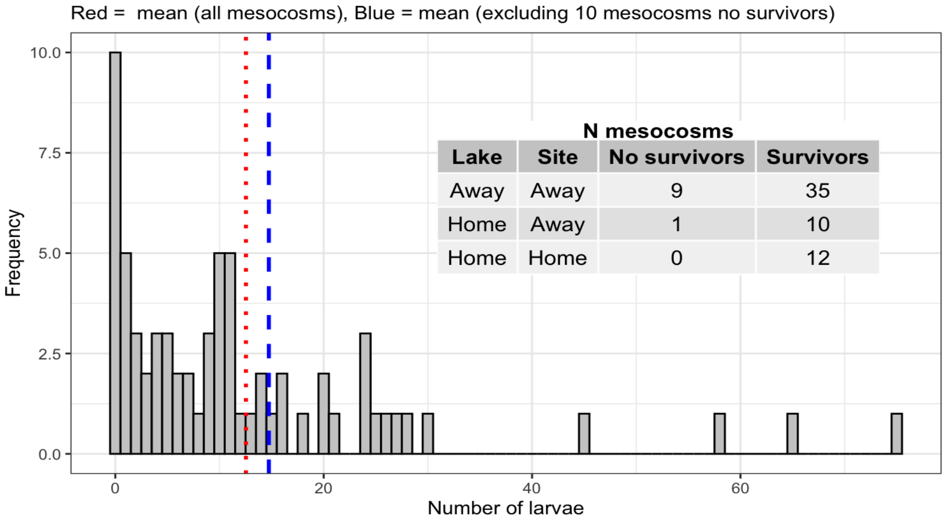


**N mesocosms**

| Lake | Site | No survivors | Survivors |
|---|---|---|---|
| Away | Away | 9 | 35 |
| Home | Away | 1 | 10 |
| Home | Home | 0 | 12 |

**Figure S1. Histogram of number of alive larvae out of the 200 eggs after 28 days in the mesocosms.** The dashed blue vertical line represents the mean number of survivors within the mesocosms (14.7), and the dotted red vertical line the mean after excluding the 10 mesocosms with zero survivors (12.5). The insert table displays the number of mesocosms with or without retrieved survivors for the different experimental manipulations of “home” and “away” lake and site.

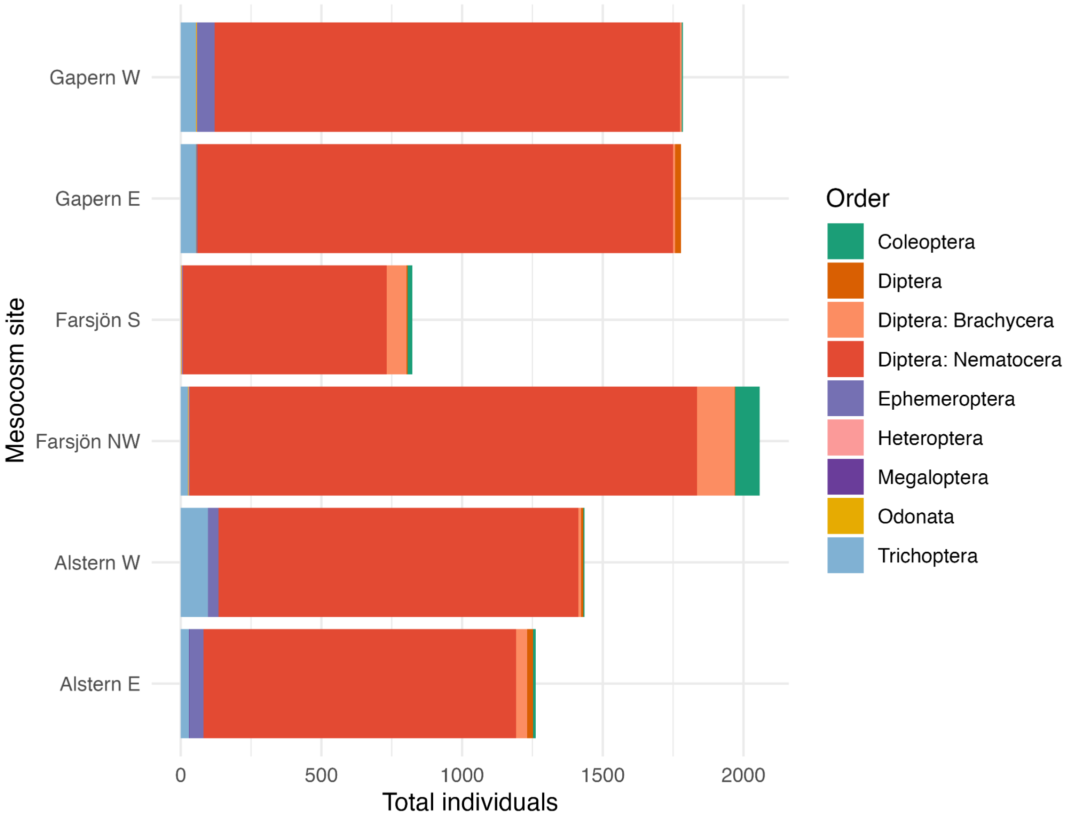


**Fig S2.** Order (two main suborders diptera) composition aquatic taxa emergence traps, per mesocosm site.

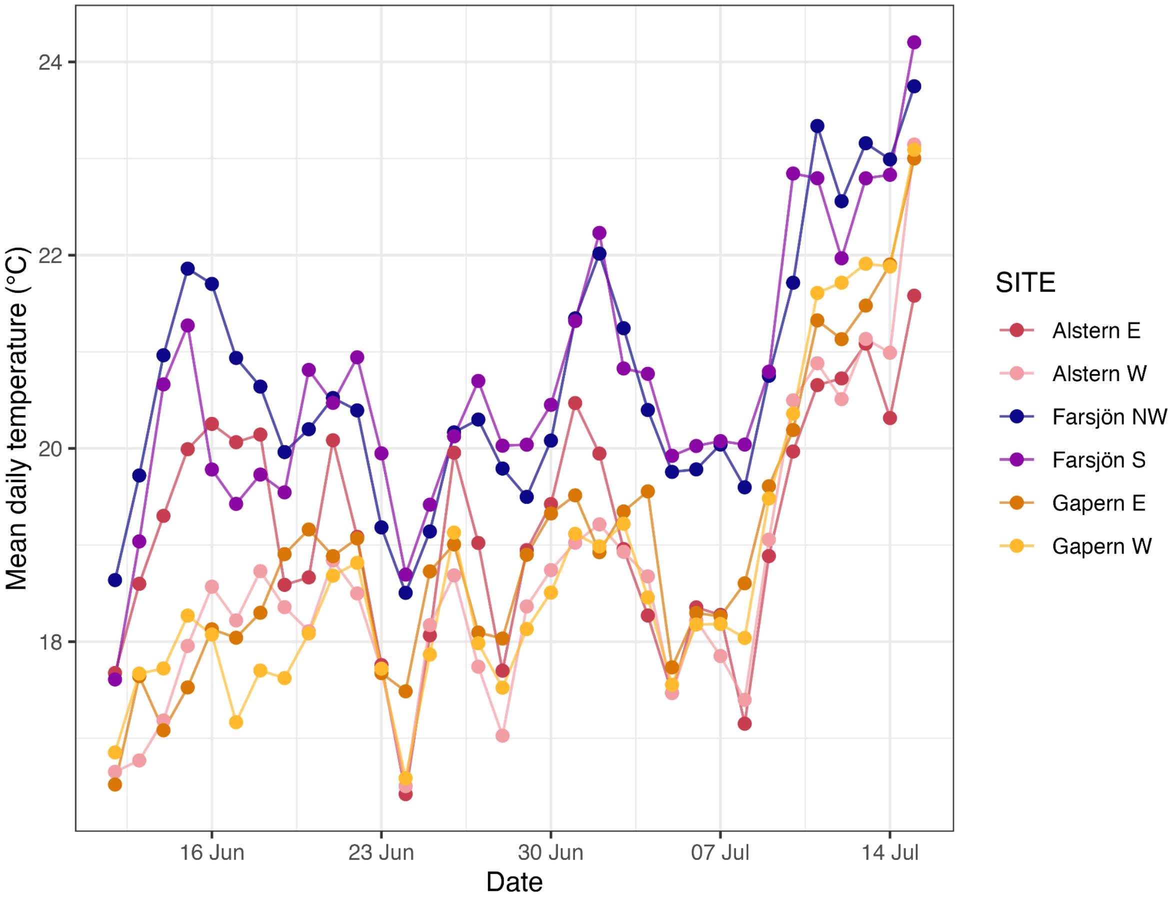


**Figure S3.** Mean daily temperature at mesocosm sites between 12th of June and 15th of July 2025.

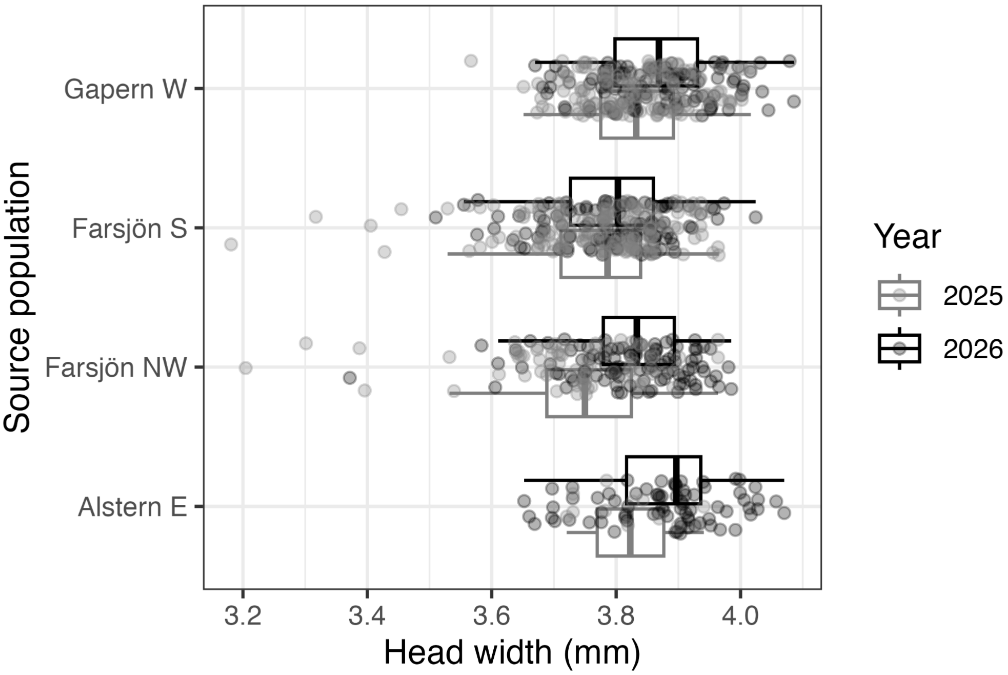


**Figure S4.** Head widths of adult damselflies in 2025 and 2026 from the four source populations.

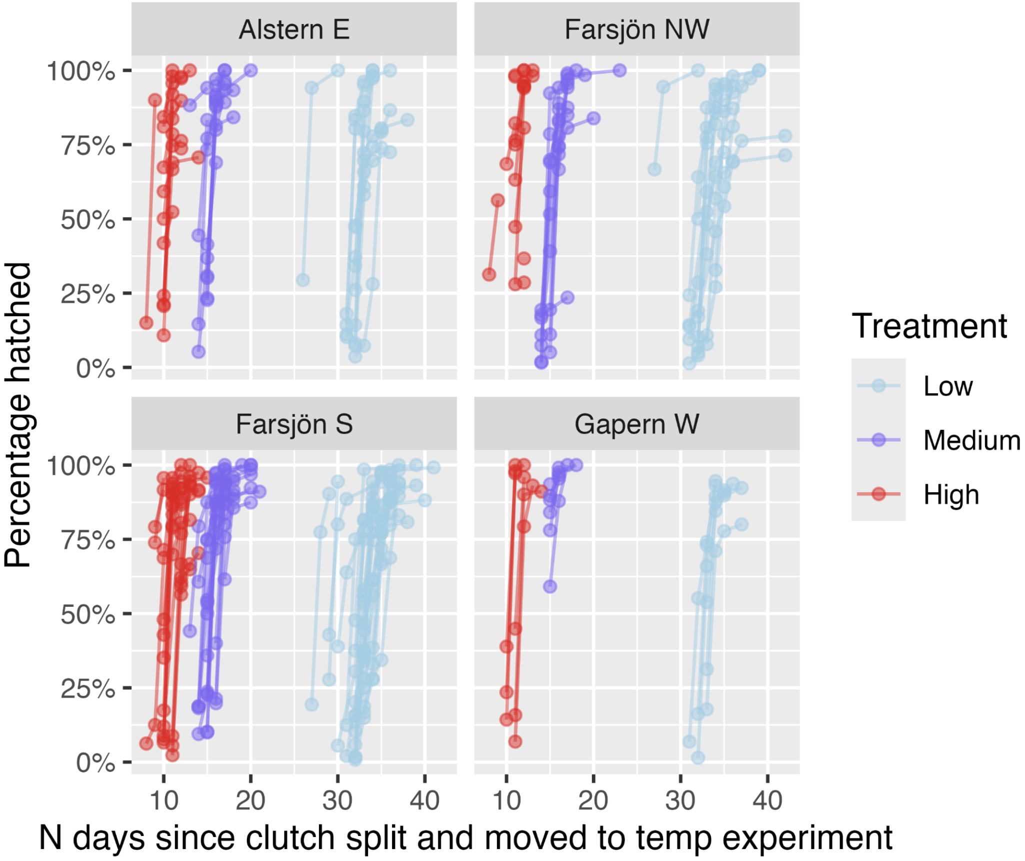


**Figure S5.** Hatching curves per source population and temperature treatment.

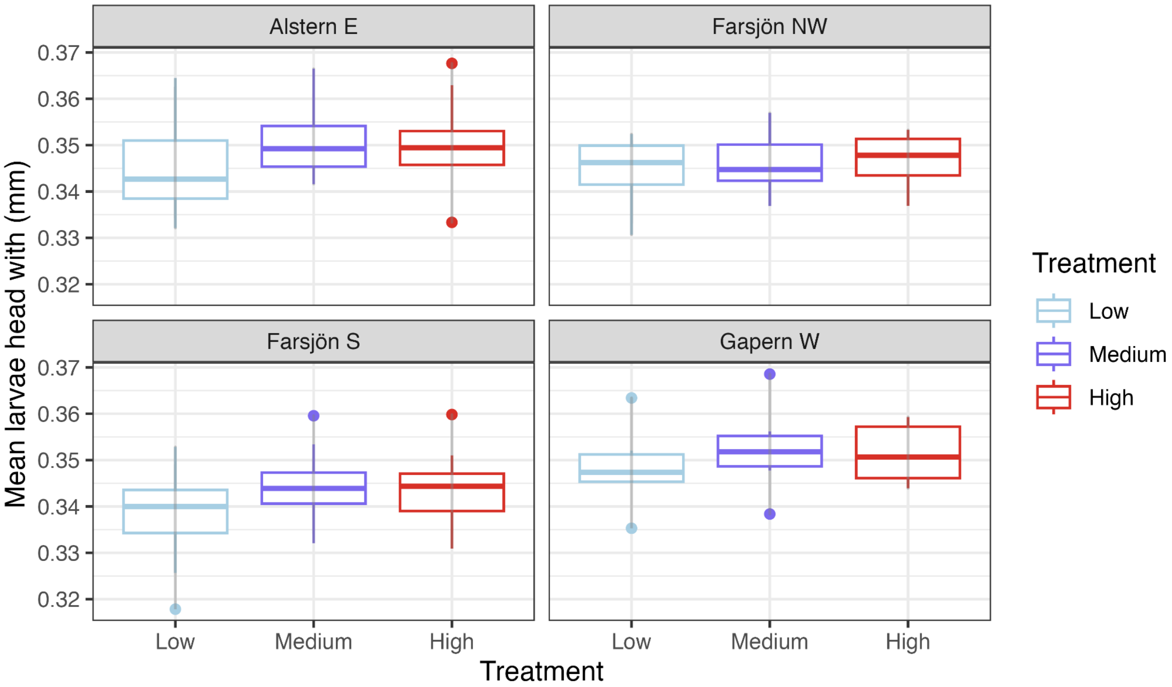


**Figure S6.** Hatching larvae size common garden experiment per temperature treatment (low, medium and high) and source population (Alstern E, Farsjön NW, Farsjön S and Gapern W).
